# Signatures of genomic diversity loss and inbreeding in a migratory wetland specialist bird following anthropogenic habitat loss

**DOI:** 10.64898/2026.12.10.772976

**Authors:** Justyna Kubacka, Wiktor Kuśmirek, Jochen Bellebaum, Andrzej Dyrcz, Benedikt Giessing, Martin Päckert, Michael Wink

## Abstract

Habitat specialists are vulnerable to habitat loss and fragmentation. The aquatic warbler, a long-distance migrant and a rare European songbird, breeds in open wetland. Its habitats formerly extended from the Netherlands to western Siberia but wetland destruction over >500 years contracted them to east-central Europe. Here, we examined genomic diversity, inbreeding and recent effective population size in two populations – range-extreme, declining Pomerania (1990s) and well-connected, large and stable Biebrza (1997 and 2018) – using high-coverage whole-genome sequencing. Heterozygosity was low compared to other studied avian taxa and resembled values identified for threatened bird species. Genetic differentiation was weak (*Fst*=0.017) with no population structuring. Pomerania had more long (>1Mb) runs of homozygosity (ROHs), higher inbreeding coefficient (*F_ROH_*), lower heterozygosity and higher inbreeding depression risk than Biebrza. Recent *N_e_* was <200 in Pomerania, suggesting threatened evolutionary adaptive potential but >1,000 in Biebrza. In all spatio-temporal samples, the *N_e_*-to-census-size ratio was low (∼0.25) relative to other birds, indicating a high population size required to retain adaptive potential. Short-term *N_e_* trajectory showed a steep genetic bottleneck around the industrial revolution and low *N_e_* since then, with low *N_e_* in Pomerania lasting longer compared to Biebrza. Heterozygosity, ROHs and *Ne* remained stable in Biebrza over ∼20 years. We demonstrate that the genetic condition of the range-extreme population deteriorated and genetic drift accelerated despite apparent genetic connectivity. Our results showcase a flagship wetland specialist affected by modern history habitat loss of unprecedented magnitude and can be generalised to other mobile stenoecious taxa imperilled by anthropogenic habitat loss.

## INTRODUCTION

Habitat loss and fragmentation is one of the key threats to species persistence worldwide (Fahrig, 2001, 2002, 2003; Wiegand *et al*., 2005), which limit population productivity and enhance the negative action of stochastic events, genetic drift and inbreeding, ultimately increasing extinction risk (Spielman *et al*., 2004; Frankham, 2005; Lino *et al*., 2019). Crucially, genomic erosion (i.e. gradual decline in heterozygosity and accumulation and fixation of homozygous deleterious mutations) reflects negative effects of habitat loss before they are evoked by declining population size (Spielman *et al*., 2004; Pflüger *et al*., 2019). Habitat specialists are especially sensitive to environmental loss and fragmentation, making them more prone to extinction compared to non-specialists (Pflüger *et al*., 2019). Consequently, it is central to monitor and quantify genomic effects of habitat loss and fragmentation on habitat specialist species, to timely prevent population decline and accurately predict extinction risk (Vitorino *et al*., 2019; van Oosterhout *et al*., 2026).

Wetland ecosystems are biodiversity hotspots that are especially vulnerable to the negative effects of climate change and human destruction (Junk *et al*., 2013). For instance, temperate wetlands in Europe suffer from increasing droughts due to insufficient snow cover duration in winter and decreasing precipitation, on top of past human-caused drainage. With climate change, organisms adapted to thrive in wetlands face fast-changing environmental conditions, such as extensively variable water levels or low predictability of arthropod food availability and are additionally challenged with more variable weather events and changing community of predators and parasites. Preserving genetic variation appears to be especially important for wetland-dwelling taxa to maintain their evolutionary potential.

A flagship species of the historically vast European temperate mires is the aquatic warbler *Acrocephalus paludicola*. This passerine songbird, a long-distance migrant wintering in sub-Saharan Africa, is a habitat specialist breeding mainly in fens, a type of permanently water-logged, moderately-nutrient-rich mire with low grassy vegetation, typically dominated by sedges (*Carex* sp.) (Tanneberger, 2018a). Its breeding range once stretched from the Netherlands, Belgium and France in the west to western Siberia in the east (Flade *et al*., 2018). Beginning as early as in Neolithic times, more intensively from the Middle Ages and even faster since the onset of the industrial revolution approximately 250 years ago, fens have been lost across Eurasia consequent on peat extraction, changes in hydrological regime, drainage, eutrophication, and plant succession that followed abandonment of hay-mowing practices (Joosten and Tanneberger, 2017; Tanneberger *et al*., 2018; Fluet-Chouinard *et al*., 2023). As a result, the aquatic warbler population declined by more than an order of magnitude in the 20th century alone (Briedis and Keišs, 2016). Due to the pace of the decline and the range of breeding habitat loss, the aquatic warbler is listed as globally threatened (IUCN Vulnerable) (BirdLife International, 2022). In the recent decade, the world population size has been estimated at around 6,000-12,000 singing males (Flade *et al*., 2018; Tanneberger and Schulze-Hagen, 2026), and today the species is restricted to east-central Europe. The current population is estimated to represent less than 1% of its historical baseline (Tanneberger and Schulze-Hagen, 2026).

While still having moderate global population size, following the decline in numbers the aquatic warbler is expected to suffer accelerated genetic drift and increased isolation. The asymmetric male breeding success, with few males dominating the production of young (Dyrcz *et al*., 2002, 2005; Kubacka *et al*., 2026), could further restrain the number of effective breeders. To date, only one study addressed the genetic condition in the aquatic warbler, implying low heterozygosity in two populations but very weak genetic population structure, indicative of high recent gene flow (Kubacka *et al*., 2024). However, the study relied on a limited number (10-11) of microsatellite markers, which constrained inference, and did not enable quantification of inbreeding and effective population size trajectory. Another study, using SNPs (single nucleotide polymorphisms) identified with reduced-representation sequencing found phenotype-dependent inbreeding depression in male breeding success (Kubacka *et al*., 2026), suggesting that genetic drift could have exposed inbreeding load in smaller males. However, inbreeding could not be established with high confidence due to a moderate number of genomic markers (∼3,000 SNPs). Therefore, accurate and informative assessment of aquatic warbler genomic health remains poorly understood. Filling this gap is pressing, as it is pre-requisite to evaluate extinction risk, which so far has lacked accounting for genomic factors (Arbeiter *et al*., 2026), and to guide conservation actions, such as ongoing translocations (Morkvėnas *et al*., 2025). Being a migratory flagship wetland species, the aquatic warbler is an excellent model species to quantify genomic effects of modern-time anthropogenic destruction and fragmentation of wetlands on populations of a vagile habitat specialist.

Here, our goal was to determine genomic health in two aquatic warbler populations: Pomerania – nearly extinct by ∼2022, sampled in 1999 when it was a fast-declining, moderately-sized and spatially isolated westernmost population; and Biebrza, a stable, large-sized and well-connected core population, sampled in 1997 and two decades later following habitat restoration actions. Using high-coverage whole-genome sequencing, we quantified genomic diversity, inbreeding, recent effective population size (*N_e_*), and the short-term historical trajectory of *N_e_*. We aimed to compare genomic erosion in space and time, to find if genomic diversity has changed in Biebrza and whether its depletion could have contributed to the population decline of Pomerania, and to inspect its change during the time of accelerated wetland loss in Europe. Our study provides accurate genomic indicators in an avian habitat specialist that is not yet on the brink of extinction but is potentially exposed to genetic load due to dramatic habitat loss and population decline over the last two centuries. Our results will be translatable to other stenoecious species with high dispersal potential that have experienced loss of their breeding environments in the recent past.

## MATERIALS AND METHODS

### Study area and sampling

The study was conducted in two geographical aquatic warbler populations. The Biebrza population (henceforth Biebrza) was represented by birds sampled in the Ławki Mire of the Biebrza Valley, north-eastern Poland (N 53°17′11.4′′, E 22°33′49.2′′) in 1997 and 2018. The Pomeranian population (henceforth Pomerania) was represented by birds sampled in Karsiborska Kępa, north-western Poland (N 53°51’28.0”, E 14°19’45.0”) in 1999 (Fig. 1a). Census population sizes in the aquatic warbler are obtained by counting singing males in the field, the number of which correlates with nest density (Kubacka *et al*., 2014). Between 1997-2018, Biebrza was a stable, large (∼2,000-2,500 singing males) and well-connected core breeding site, holding c. 25% of the global population (Flade *et al*., 2018; Stasiak and Szczęch, 2024). In 1999, Pomerania consisted of a few small breeding sites located in the coastal area of the Polish-German border and southwards along the Oder valley until the Warta river mouth (Fig. 1a). It was a fast-declining and moderately-sized population (∼200-250 singing males) (Krogulec and Kloskowski, 2003; Bellebaum and Tanneberger, 2016; Flade *et al*., 2018). Pomerania had nearly gone extinct by ∼2022 and since 2023 is being restored by repeated translocations of aquatic warblers from Biebrza. Between 1997-2018, the aquatic warbler habitat was restricted to east-central Europe (Fig. 1a), with additional, scarce records in western Siberia only until 2000 (Flade *et al*., 2018). Since mid-18th-century, when indutrial revolution and wetland loss both accelerated, aquatic warbler breeding habitats west of Poland had nearly disappeared before 1997 and were also being lost in east-central Europe until at least 2014 (Fig. 1c).

**Fig. 1.**
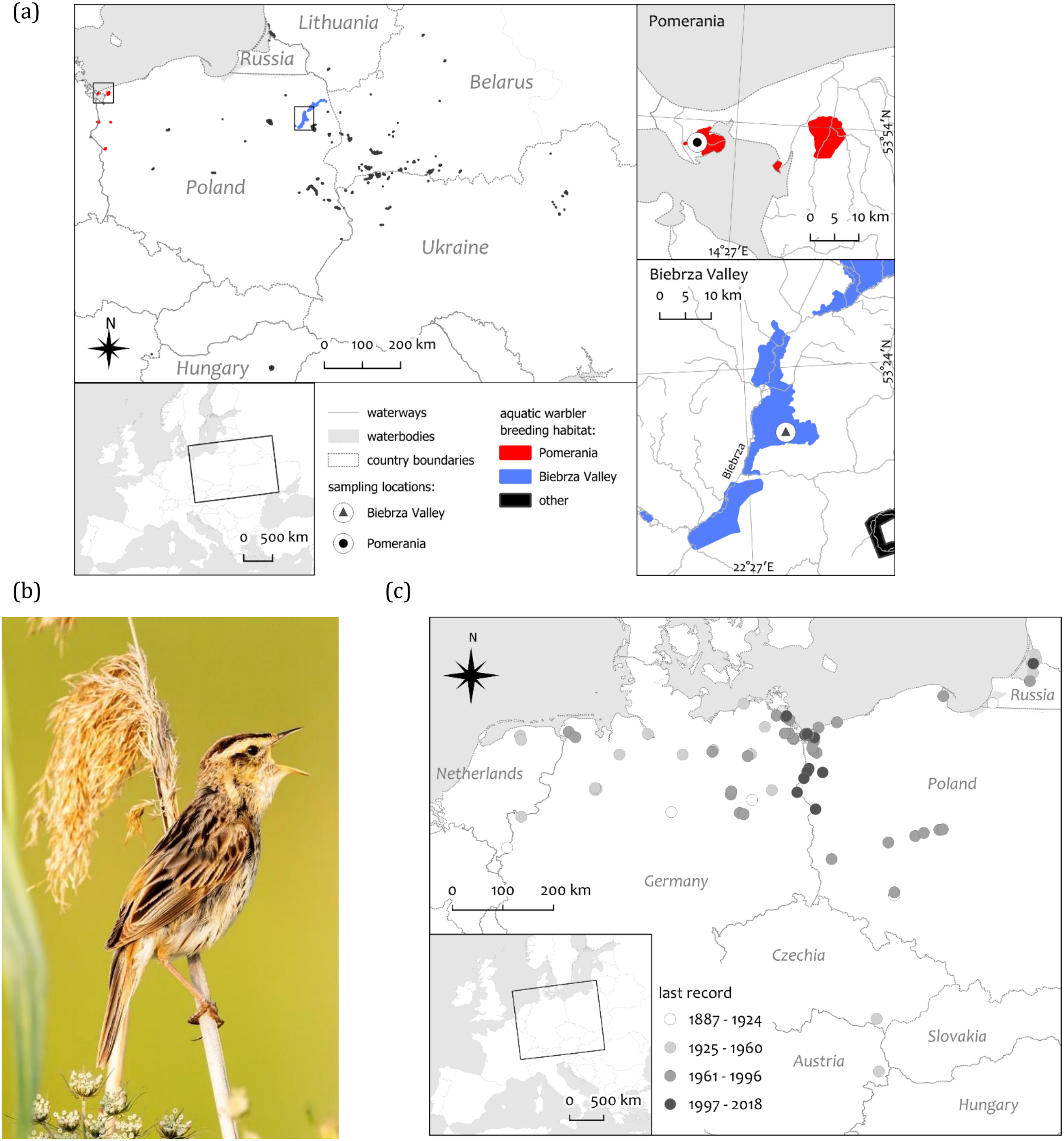
(a) Aquatic warbler sampling areas in the Biebrza Valley (years 1997 and 2018) and Pomerania (1999). The breeding habitat refers to the area of occupancy as of 1997-2018, excluding western Siberia. (b) An aquatic warbler singing male. Photo courtesy of Žymantas Morkvėnas. (c) European aquatic warbler breeding sites with known last records until 2018, compiled from regional 19th and 20th century avifauna publications and information from museum collections, after (Flade *et al*., 2018) with modifications. The maps in (a) and (c) were created by Alina Gerlée.

Across the aquatic warbler breeding range, the prevailing breeding habitat is permanently water-logged, mesotrophic or slightly eutrophic sedge (*Carex* spp.) fens (peatland fed by mineral-rich, alkaline or neutral groundwater or surface water). The species also breeds in transformed fen mires, such as wet meadows dominated by sedges, and in floodplain meadows (Tanneberger *et al*., 2018). Around 2005, conservation activities started in the Biebrza Valley (shrub removal and mowing) to restore aquatic warbler breeding habitat (Marczakiewicz, 2018; Tanneberger, 2018b). The sampling design thus enabled both spatial comparison, with the two populations being separated by c. 600 km of land with scarce breeding area in between (Fig. 1a), and temporal comparison before and after onset of habitat management in one of the main global populations.

We relied on blood samples collected in earlier studies (Dyrcz *et al*., 2002; Giessing, 2002; Kubacka *et al*., 2026). Between May and July, adult individuals (past their first calendar year) were caught with mist-nets and marked with unique numbered metal rings. Blood samples were obtained through puncture of the brachial vein with a sterile needle and 10-120 ul of blood were collected into a glass capillary. Blood samples were placed in vials filled with 96% EtOH or SDS/EDTA buffer. The SDS/EDTA samples were stored short-term at –20°C and transferred to – 80°C for long-term storage. In total, samples from 60 individuals were used (2 females and 20 males in Biebrza 1997; 1 female and 20 males in Pomerania 1999; 1 female and 16 males in Biebrza 2018).

The study observed the Polish animal welfare and conservation law. Bird capture was conducted under permits from the Chief Conservator of Nature and the Polish Ministry of Environment (DOP-WPN.286.38.2016.AN, DOP-WPN.286.40.2016.AN). Ringing was performed by licensed ringers. The 2018 blood samples were collected under a permit from the I Local Ethical Committee in Warsaw (185/2016).

### DNA extraction, library preparation and sequencing

High molecular weight DNA was extracted using kits with DNA binding columns (Blood Mini and Sherlock AX; A&A Biotechnology, Poland) and a phenol-chloroform method (Sambrook and Russell, 2001). DNA concentration, measured fluorometrically with a Qubit 3.0 or Picogreen instrument, ranged between 15-149 ng/μl (Supplemental Table S1). DNA extraction took place in 2018 (the 2018 samples) and 2024 (the 1997 and 1999 samples). Extracted DNA was stored in Tris buffer under –20°C until sequencing in 2025.

Libraries were prepared by an external company with the Novogene NGS DNA Library Prep Set (Cat No. PT004), using a PCR protocol (11 cycles). Whole-genome sequencing was performed on an Illumina NovaSeq X Plus Series instrument at 2×150 bp.

### Bioinformatic processing

Raw sequencing reads were processed for quality control and trimming using fastp version 0.24.1 (Chen *et al*., 2018). Adapter sequences were automatically detected for paired-end data. Ten bases were removed from the 5′ ends of both reads, while no trimming was applied to the 3′ ends. Additional quality filtering was performed using a sliding window approach (window size of 4 bases) with a minimum mean quality threshold of 20, applied to both read ends. Reads with an average quality score below 30 were discarded. Poly-G tails, associated with sequencing platform artifacts, were also removed.

A chromosome-level reference genome of the aquatic warbler (https://www.ncbi.nlm.nih.gov/datasets/genome/GCA_965287075.1) was used for read alignment. We used EarlGrey v.6.3.1 (Baril *et al*., 2024) to *de novo* detect repetitive elements in the reference genome, which was then hard-masked, following turning lowercase bases in the genome to uppercase. Trimmed and quality-filtered reads were aligned to the reference genome using BWA v.0.7.19 (Li, 2013), generating SAM files. These were subsequently converted to the BAM format, sorted, and indexed using SAMtools v.1.21 (Danecek *et al*., 2021). Alignments from multiple lanes corresponding to the same sample were then merged using SAMtools.

The merged BAM files were evaluated for mapping quality and coverage using Qualimap v.2.3 (Okonechnikov *et al*., 2016). Duplicate reads were identified and removed using the MarkDuplicates module from Picard v.3.4.0 (https://github.com/broadinstitute/picard), with validation stringency set to LENIENT. Post-processing alignment metrics were reassessed using Qualimap.

Variant calling was performed using the HaplotypeCaller module from GATK version 4.6.2.0 (Poplin *et al*., 2018) in the GVCF mode, generating intermediate VCF files for each sample. These files were subsequently combined using GATK CombineGVCFs, followed by joint genotyping across all samples using GATK GenotypeGVCFs. The variant file was quality-filtered with GATK and bcftools v.1.22 (Danecek *et al*., 2021) to remove SNPs with QD<2.0, FS>60.0, SOR>3.0 and MQ<40.0. Next, with bcftools, we removed SNPs located near indels, SNPs with >1 alternative allele, monomorphic SNPs, variants with depth <3 and those with genotype quality <20. Then, with VCFtools v.0.1.16 (Danecek *et al*., 2011), we filtered out SNPs with mean depth <10 and >38.23 (above 2x mean depth). Finally, using PLINK v.1.9 (Zheng *et al*., 2012), we removed SNPs with missingness >10% and variants mapped to unplaced scaffolds and sex chromosomes. No individual had missingness >10%. For part of the downstream analysis (see below), minimum allele frequency (MAF), linkage disequilibrium (LD) and relatedness filters were applied with PLINK. The MAF criterion excluded alleles with frequency <0.05 and was implemented before the site missingness filter. Unless otherwise stated, the LD filter pruned out one allele in a pair with the squared rcorrelation coefficient (*r2*) >0.2 in 50-SNP-long-windows, sliding every 10 SNPs, and was applied after the missingness filter. The relatedness filter excluded one individual in each pair with pi-hat>0.125.

### Population genomics analysis

To assess genomic diversity, we calculated genome-wide heterozygosity for each spatio-temporal sample with VCFtools and the option –-het. Heterozygosity was quantified per kbp as (N.NM-O.HOM)/GLx1,000, where N.NM and O.HOM are the non-missing and observed number of homozygous SNPs, respectively, and GL is the length of the reference genome in kbp without the masked sequences, unplaced scaffolds and sex chromosomes. To relate aquatic warbler genomic diversity to avian taxa, we compiled heterozygosity per kbp metrics from published studies (Warren *et al*., 2010; Zhan *et al*., 2013; Huang *et al*., 2013; Li *et al*., 2014, 2022, 2025; Le Duc *et al*., 2015; Corbett-Detig *et al*., 2015; Campana *et al*., 2020; Robinson *et al*., 2021; Dussex *et al*., 2021; Wang *et al*., 2021, 2022; Zou *et al*., 2021; Kyriazis *et al*., 2025a; Chen *et al*., 2025). The mean of average heterozygosity figures for each spatio-temporal aquatic warbler sample was used in this between-species comparison.

We then evaluated whether Biebrza 1997 and Pomerania 1999 were genetically differentiated. To this end, the fixation index, *Fst* (Weir and Cockerham, 1984) for Biebrza 1997 and Pomerania 1999 was calculated per SNP with VCFtools using the option --weir-fst-pop, and averaged taking the weighted average of ratios, as recommended (Bhatia *et al*., 2013). *Fst* takes values from 0 to 1, with <0.05 indicating little, 0.05-0.15 moderate, 0.15-0.25 high and >0.25 very high differentiation (Wright, 1978). Next, we inspected whether the sampled individuals form genetic clusters. This enables identifying groups that are more similar genetically, irrespective of sampling location. We ran a principal component analysis (PCA) including all spatio-temporal samples and setting the number of principal components to 10. We also inspected genetic clustering with ADMIXTURE (Alexander *et al*., 2009), running the programme for *k* (predicted number of populations) values from 1 to 6 and cross-validation with 10 folds. In PCA and ADMIXTURE, the input files were filtered for MAF, LD and high inter-individual relatedness.

We explored genomic inbreeding rates by inspecting runs of homozygosity (ROHs), calculated per population with PLINK and post-processed in the R environment v.4.5.1 (R Core Team, 2025). ROHs are tracts of homozygous genome that arise as a result of mating between related individuals. As generations pass, ROHs are broken by recombination events. The maximum gap between two consecutive SNPs was 200 kb and default options were applied otherwise, following (Meyermans *et al*., 2020). Two ROH length types were determined: (i) short ROHs >250 and <1Mb and (ii) long ROHs >1 Mb. The time when ROHs arose was calculated as *t* = 100/2*Lr*, where *t* is the number of generations before sampling, *L* is ROH length in Mb and *r* is the recombination rate (Thompson, 2013). Average recombination rates in birds based on high-density linkage maps vary between 1.5 and 3.1 cM/Mb (van Oers *et al*., 2014; Kawakami *et al*., 2014; Peñalba *et al*., 2020; Robledo-Ruiz *et al*., 2022; Prentout *et al*., 2025). In another acrocephalid, recombination rates are >2x higher in females than in males (Hansson *et al*., 2005; Akesson *et al*., 2007), which dominate our dataset. Therefore, a recombination rate of 2 cM/Mb was adopted. *t* was then converted into years taking the generation time of 2 years, assuming that most reproductively active males in a breeding season are about two years old and these older males dominate young production (Bird *et al*., 2020). Given the above assumptions, the long ROHs>1Mb reflect genetic drift acting within ∼50 years before sampling, while the short ROHs arose ∼50-200 years before sampling. We also counted the number of ROHs in each spatio-temporal sample by length class: (i) >250 kb and <1Mb, (ii) ≥1Mb and <2 Mb, (iii) ≥2Mb and <5Mb, and (iv) ≥5Mb. There were closely related individuals in Pomerania, however, they were retained for the ROH analysis since the aquatic warbler does not form family groups, sampling was performed on adult individuals without knowing kinship relationships, and due to small size and isolation of Pomerania closely related individuals might have naturally appeared in that breeding site.

Inbreeding depression risk was estimated as a product of ROH inbreeding (*F_ROH_*) and non-ROH heterozygosity (Kyriazis *et al*., 2025b). *F_ROH_* was quantified using ROHs >1Mb and >2Mb and the length of the analysed part of the reference genome (see above). While *F_ROH_* based on ROHs >2Mb was originally used by (Kyriazis *et al*., 2025b) on a dataset covering birds and mammals, the former have higher recombination rates than the latter (Stapley *et al*., 2017) and ROHs >1Mb might better reflect recent inbreeding in an avian taxon.

Recent effective population size (*Ne*) was quantified with currentNe2 v.2.0 (Santiago *et al*., 2024, 2025) and NeEstimator v.2.1 (Do *et al*., 2014). currentNe2 determines *Ne* from LD and relies on an artificial neural network. It is precise for small samples taken from large populations, and accounts for complex mating systems and population stratification. The programme requires either a genetic map or an average recombination rate. Because the former is not available for the aquatic warbler, we assumed a recombination rate of 2 cM/Mb, as above. *Ne* was quantified for Biebrza 1997, Pomerania 1999, Biebrza 2018 and, assuming at least two subpopulations, for the first two of these together. A subset of 1,900,000 SNPs was used, randomly drawn from the 13 largest chromosomes using PLINK. Default parameters were adopted otherwise. A 90% confidence interval around *Ne* is calculated by the programme. The *Ne* estimated with currentNe2 refers to the most recent generations, and the more chromosomes in an organism (and hence lower linkage disequilibrium), the more recent generations shape the contemporary *Ne* (Santiago *et al*., 2024). In NeEstimator, we used SNPs LD-pruned with PLINK in 1-Mb and 5-Mb windows (to see whether linkage affects estimates), sliding by one SNP and removing one site in a pair with *r^2^*>0.2 in each window. The variant file was then split into populations, and 20,000 SNPs were randomly selected from each group. Because MAF affects *Ne* estimated in this programme (Do *et al*., 2014) and our sample sizes were moderate, we applied *Pcrit* (the minimum allele frequency required for an allele to be included when calculating *Ne*) of 0.03, 0.05 and 0.10. Two methods were used: the LD (Biebrza 1997, Pomerania 1999, Biebrza 2018 and Biebrza 1997+Pomerania 1999) and the temporal method (Biebrza 1997+2018) (Wang *et al*., 2016). Although non-overlapping generations, random mating and no immigration cannot be fully met in the aquatic warbler, of the available methods of *Ne* calculation, the LD and the temporal method appear to be the most suitable for this species given our dataset. For example, the heterozygosity excess and the molecular coancestry method are more suitable for organisms that produce a high number of progeny and have low survival (Zhdanova and Pudovkin, 2008; Nomura, 2008).

In addition to the contemporary *Ne*, we calculated the effective to census population size ratio (*Ne*/*Nc*), which has relevance to conservation management (Waples, 2024). We adopted the census population sizes of ∼400 reproductively mature individuals in Pomerania 1999 (Bellebaum and Tanneberger, 2016; Flade *et al*., 2018); and ∼4,000 and ∼5,000 in Biebrza 1997 and 2018, respectively (Stasiak and Szczęch, 2024). Because the available evidence suggests that the aquatic warbler breeding sites in eastern Poland, and possibly also in the whole core breeding area (Fig. 1a) shows little differentiation and could therefore form a meta-population (Kubacka *et al*., 2024), we also calculated *Ne*/*Nc* for Biebrza by taking the census size of the Polish-Belarussian-Ukrainian-Lithuanian meta-population. We assumed it to be ∼30,000 in the 1990s and ∼24,000 in the 2010s (Flade *et al*., 2018; BirdLife International, 2022). The harmonic mean of recent *Ne* estimates for each spatio-temporal sample was used to calculate *Ne*/*Nc*.

Short-term *Ne* trajectory was reconstructed with GONE (Santiago *et al*., 2020), with the recombination rate set to 2 cM/Mb. Default parameters were used otherwise, including the maximum number of SNPs per chromosome of 50,000. To determine error around *Ne* trajectory estimation, 20 GONE runs per each population were performed, with each run randomly sampling 50,000 SNPs per chromosome. 90% confidence intervals were then calculated (Santiago *et al*., 2020). We present *Ne* change over 200 generations before sampling, as for this time window GONE estimates are the most accurate (Santiago *et al*., 2020). A generation time of two years was adopted (Bird *et al*., 2020).

### Statistical analysis

Statistical analysis and visualisation were conducted in the R environment. Heterozygosity per kbp, short ROHs, long ROHs, *F_ROH_* and inbreeding depression risk were compared between: Pomerania 1997 and Biebrza 1999; and between the two Biebrza timepoints, using the Wilcoxon rank sum exact test. Results were visualised with package ggplot2 (Wickham, 2016) and custom code.

## RESULTS

The obtained sequencing output was 33.2-79.2 Gb (221.6-527.9 million raw reads) per individual, corresponding to a raw sequencing depth of 27.7-66.0x (Supplemental Table S1). Fastp quality filter statistics are summarised in Supplemental Table S2. 70.0-87.8% of quality-filtered reads mapped to the reference genome (Supplemental Table S3). The final mean depth of coverage after deduplication was 17.4X (range 11.8-35.8X; Supplemental Table S4). The final number of filtered SNPs was 5,430,303 before and 813,683 after the LD and MAF filters.

### Genetic differentiation (*Fst*) and clustering

The Biebrza 1997 vs Pomerania *Fst* was 0.017, indicating very low genetic differentiation based on changes in allele frequencies. The PCA showed tight clustering of both Biebrza temporal samples separately of Pomerania, suggesting relative genomic dissimilarity between the two populations. The geographic separation was explained by PC1, while PC2 showed a pattern consistent with accelerated action of genetic drift in Pomerania, in which individuals were more spread out (Fig. 2a). However, the most probable number of ADMIXTURE populations in 1997/1999 was one, as the CV was lowest for *k*= 1 (Fig. 2b). Overall, our results do not provide support for genetic separation among Biebrza and Pomerania in the 1990s.

**Fig. 2.**
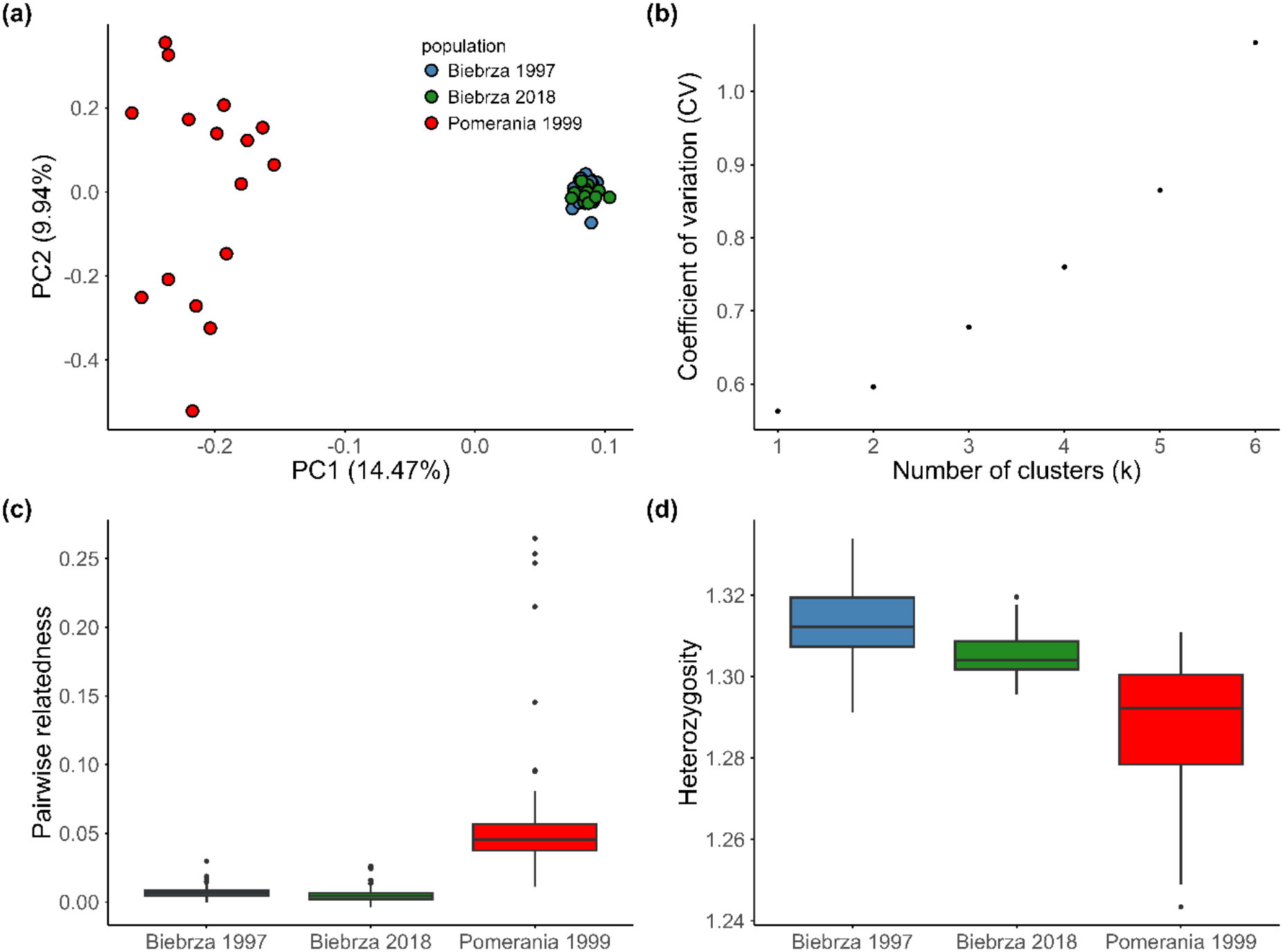
Between- and within-population diversity and relatedness in aquatic warblers. (a) Results of a principal component analysis (PCA). PC1 – first and PC2 – second principal component, respectively. (b) With the lowest coefficient of variation (CV) at k= 1, ADMIXTURE did not support more than one cluster among Biebrza 1997 and Pomerania 1999 individuals. (c) Pairwise relatedness by population. (d) Individual heterozygosity per kbp by population. In (c) and (d) horizontal lines denote the median, boxes show the interquartile range (IQR), whiskers refer to 1.5x IQR, and points show observations beyond the 1.5x IQR

### Relatedness and heterozygosity

Compared to Biebrza 1997, Pomerania showed higher pairwise relatedness (*W*= 58, *P*< 0.001) and only in Pomerania were close-kin relationships detected, corresponding to grandparent-grandoffspring / half-sib (0.25) or first-cousin (0.125) (Fig. 2c). Relatedness was also slightly higher within Biebrza 1997 relative to 2018 (W = 21,079, *P*< 0.001). Heterozygosity per kbp was lower in Pomerania compared to Biebrza 1997 (*W*= 425, *P*< 0.001), and in Biebrza 2018 compared to 1997 (*W*= 273, *P*= 0.014; Fig. 2d). The median heterozygosity per kbp was 1.29×10^-3^, 1.31×10^-3^ and 1.30×10^-3^ in Pomerania 1999, Biebrza 1997 and Biebrza 2018, respectively. This is in the 38th percentile among other avian species with published heterozygosity per bp estimates, with 52/82 species harbouring higher genomic heterozygosity (Fig. 3). The same pattern can be seen when comparing the aquatic warbler with other passerines (38th percentile). The aquatic warbler’s heterozygosity per bp is in the 56th percentile among threatened avian species (IUCN categories VU, NT, EN, and CR) and in the 23rd percentile among non-threatened species (IUCN category LC) (Fig 3).

**Fig. 3.**
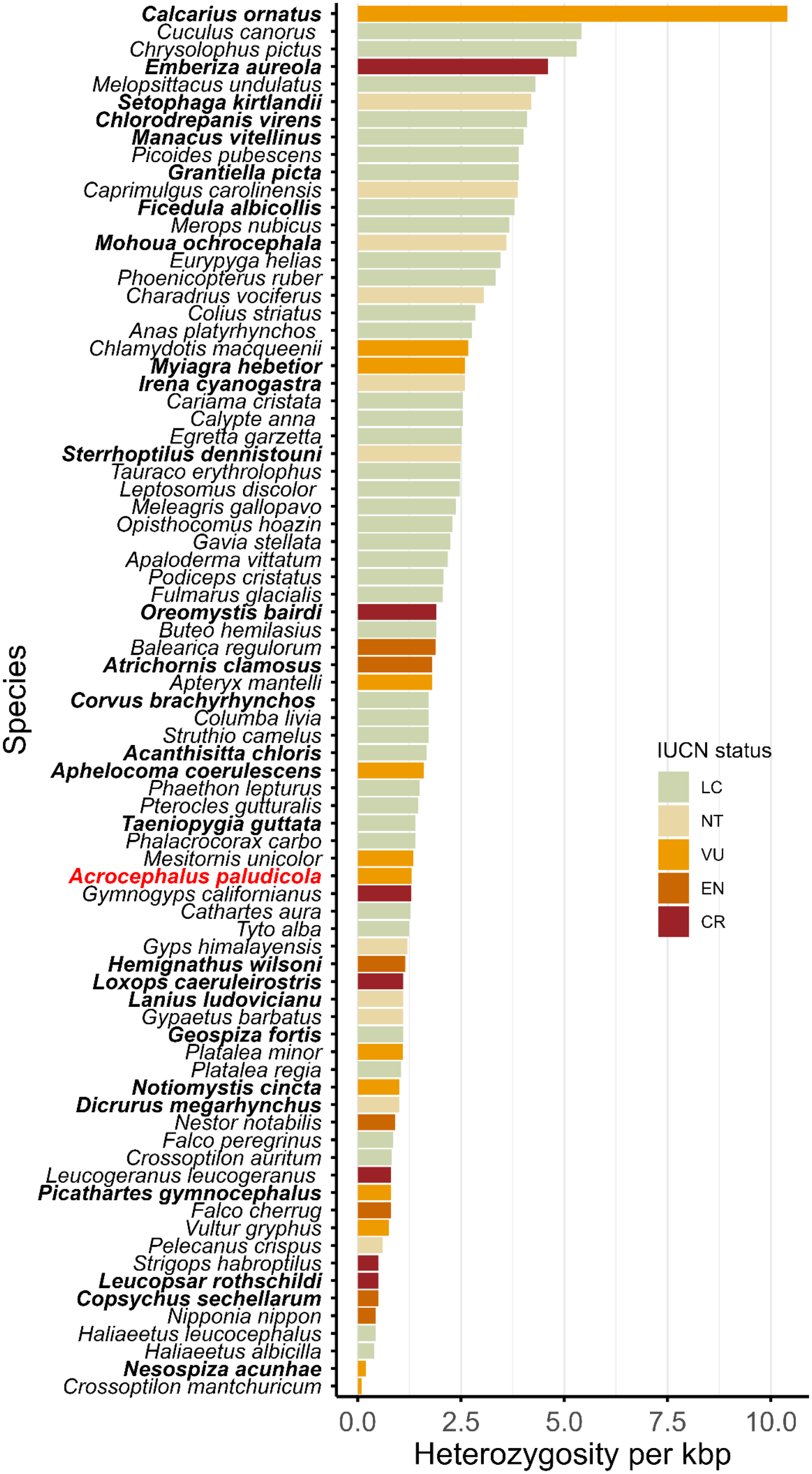
Published estimates of heterozygosity per callable genome in avian taxa. The aquatic warbler is marked in bold red, and other passerine species are marked in bold. The IUCN status denotes conservation categories as of Red List 2026-1 version: LC – least concern, NT – near-threatened, VU – vulnerable, EN – endangered, CR – critically endangered

### Runs of homozygosity

The total length of short ROHs 250kb–1Mb (median: Biebrza 1997 17.4 Mbp, Biebrza 2018 22.2 Mbp and Pomerania 1999 19.2 Mbp), indicative of close-kin mating events occurring within ∼50-200 years prior to sampling, tended to be higher in Pomerania 1999 compared to Biebrza 1997 (*W*= 155, *P*= 0.066) but did not change over time in Biebrza (*W*= 135, *P*= 0.146, Fig. 4a). In contrast, the total length of long ROHs>1Mb (median: Biebrza 1997 4.8 Mbp, Biebrza 2018 5.4 Mbp and Pomerania 1999 19.4 Mbp), indicative of close-kin mating occurring within ∼50 years preceding sampling, was clearly higher in Pomerania 1999 compared to Biebrza 1997 (*W*= 96, *P*= 0.001) but did not differ between the two timepoints in Biebrza (*W*= 165.5, *P*= 0.552, Fig. 4b). *F_ROH_*, based on ROHs>250 kb, (median: Biebrza 1997 0.029, Biebrza 2018 0.035 and Pomerania 1999 0.053) was higher in Pomerania 1999 compared to Biebrza 1997 (*W*= 100, *P*= 0.001) but did not vary by time in Biebrza (*W*= 157, *P*= 0.408, Fig. 4c). The difference in total ROH length and *F_ROH_* between Biebrza 1999 and Pomerania 1997 was consequent on more ROHs >2Mb in the latter, which arose in the last 25 years before sampling (Fig. 4d).

**Fig. 4.**
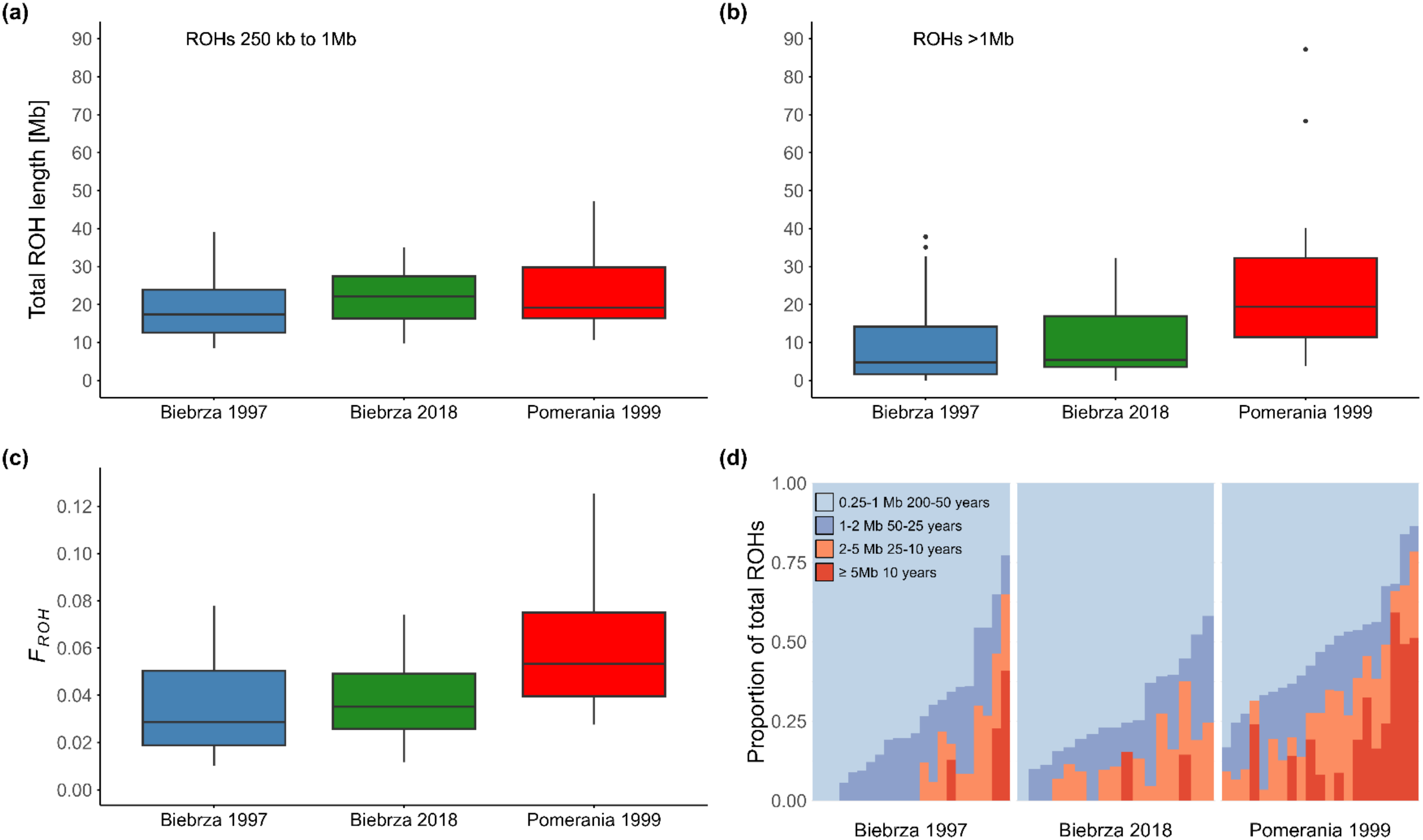
Runs of homozygosity (ROHs) and genomic inbreeding rate in aquatic warblers by population. (a) Total length of short ROHs. (b) Total length of long ROHs. (c) Inbreeding coefficient (*F_ROH_*), calculated from ROHs> 250 kb across the analysed part of the genome. (d) Proportion of total ROH by length class and the corresponding time before sampling when ROHs of given length arose. Each bar represents one individual. In (a)-(c) horizontal lines denote the median, boxes show the interquartile range (IQR), whiskers refer to 1.5x IQR, and points show observations beyond the 1.5x IQR

### Inbreeding depression risk

When considering *F_ROH_* based on ROHs>1Mb, Pomerania 1999 had about 4x higher inbreeding depression risk relative to Biebrza 1997 (median 0.0271 and 0.0067, respectively; *W*= 96, *P*= 0.001), while inbreeding depression risk did not differ between Biebrza 1997 and 2018 (median 0.0075 in the latter, *W*= 164.5, *P*= 0.533). The higher inbreeding depression risk in Pomerania was driven by its higher *F_ROH_* based on ROHs>1Mb compared to Biebrza 1997 (*W*= 96, *P*= 0.001; Supplemental Fig. S1a), as the two did not vary by non-ROH heterozygosity (*W*= 284, *P*= 0.204). The median inbreeding depression risk based on ROHs> 2Mb was higher in Pomerania compared to Biebrza 1997 (0.0000 and 0.0133, respectively; *W*= 86, *P*< 0.001). This was explained by higher *F_ROH_* based on ROHs>2Mb in the former (*W*= 84, *P*< 0.001; Supplemental Fig. S1b) with non-ROH heterozygosity tending to be higher in Biebrza 1997 (*W*= 311, *P*= 0.053). The median ROH>2Mb inbreeding depression risk did not vary significantly between the two Biebrza timepoints (0.0035 in 2018; *W*= 143, *P*= 0.202).

### Recent *Ne* and *Ne*/*Nc*

Considering the currentNe2 results over the whole genome and NeEstimator results for *Pcrit* 0.05 and LD pruning in 1 Mb windows, *Ne* was ∼77-150 in Pomerania 1999, ∼6,200-10,000 in Biebrza 1997 and ∼2,200-8,000 in Biebrza 2018. For Pomerania 1999 and Biebrza 1997 combined, *Ne* was ∼380-555 (Fig. 5a, Supplemental Table S5). Except for Biebrza 2018, *Ne* estimates from NeEstimator were systematically lower compared to those from currentNe2 (Supplemental Table S5). For Biebrza 2018, the currentNe2 estimates from different chromosomes and NeEstimator estimates from 5Mb-window LD pruning were higher and less precise than those obtained with currentNe2 over the whole genome and NeEstimator with 1Mb-window LD pruning (Supplemental Table S5). *Ne*/*Nc* was 0.26 for Biebrza 1997 (calculated for the metapopulation *Nc*), 0.25 for Pomerania 1999 (calculated for the local population *Nc*) and 0.26 for Biebrza 2018 (metapopulation *Nc*).

**Fig. 5.**
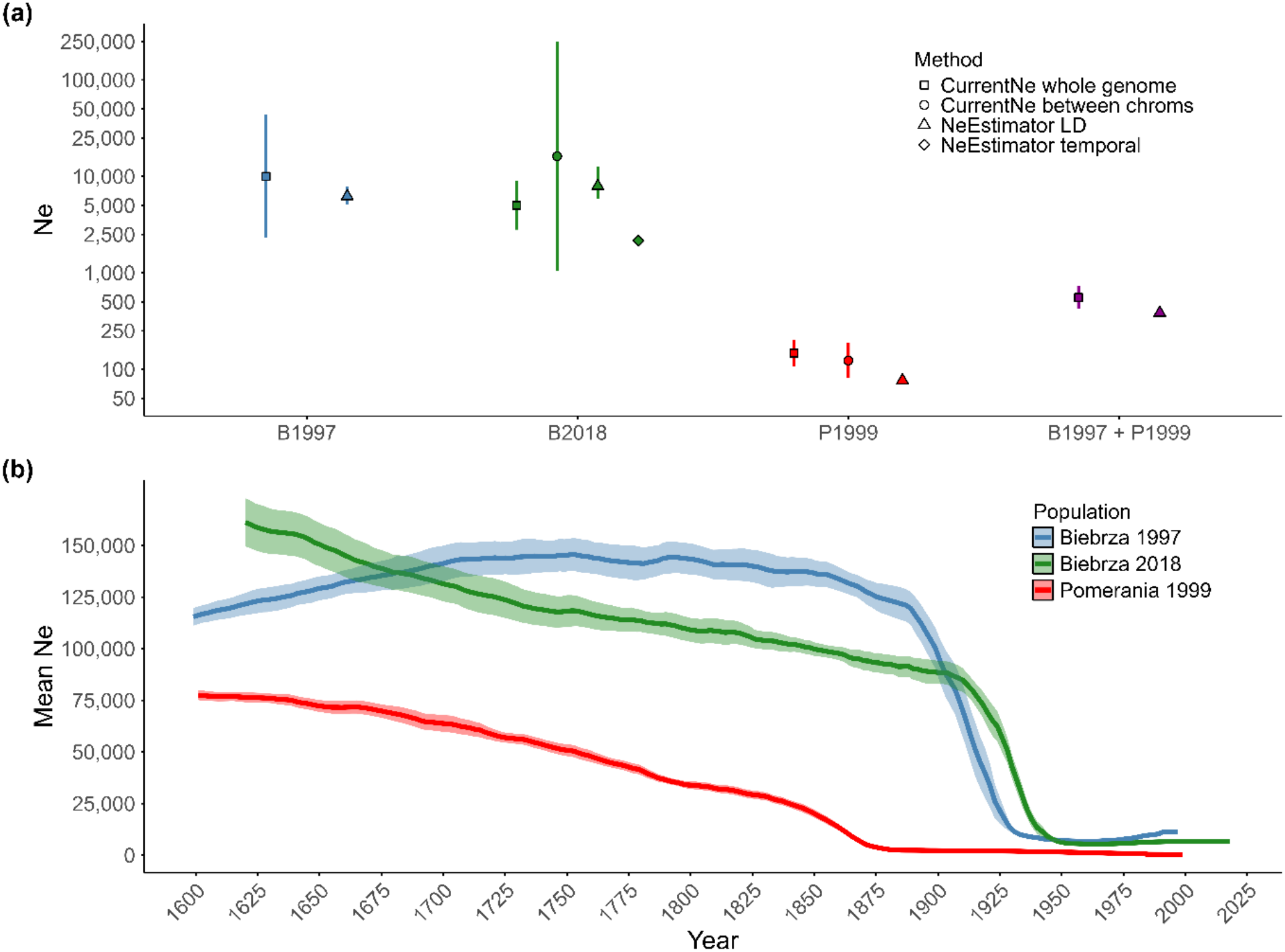
Recent and historical effective population size (Ne). (a) *Ne* in recent generations before sampling, inferred with CurrentNe and NeEstimator. The CurrentNe2 solution for Biebrza 1997 using LD over SNPs located on different chromosomes did not converge. B - Biebrza, P – Pomerania. (b) Historical *Ne* trajectory over 200 generations before sampling (1 generation = 2 years), generated with GONE. Whiskers in CurrentNe estimates and bands in GONE estimates denote 90% confidence intervals (the latter was calculated over loci from 20 GONE runs); whiskers in NeEstimator estimates denote 95% parametric confidence intervals.

### *Ne* short-term trajectory

The GONE analysis indicated that the aquatic warbler meta-population went through a recent steep genetic bottleneck (Fig. 5b). Both Biebrza temporal samples revealed a similar picture, although they varied in the dynamics of the decline. This could also be caused by variation between individuals. The bottleneck in Pomerania preceded the decline in Biebrza, and Pomerania remained under low *Ne* for longer.

## DISCUSSION

We have explored past and current genomic diversity and inbreeding in a vagile avian habitat specialist that breeds in highly fragmented wetland landscape. Our results show that the dramatic decline of the aquatic warbler population must have gone hand in hand with a genetic bottleneck in evolutionary recent past, which can be attributed to large-scale, anthropogenic loss of habitat following the industrial revolution in the 18th/19th century. We also demonstrate that the loss of genetic diversity and increase in inbreeding were much stronger in a declining range-extreme (Pomerania) than in a stable, large and well-connected (Biebrza) aquatic warbler population, despite apparent genetic connectivity.

Both localities had most likely belonged to one meta-population, given the low differentiation that we found and past dense fen mire distribution in Eurasia (Tanneberger and Schulze-Hagen, 2026). The low genetic differentiation between Biebrza and Pomerania at the end of the 1990s is consistent with the results of an earlier study on two populations located c. 250 km apart (Kubacka *et al*., 2024). However, because Pomerania showed a distinct pattern of elevated relatedness, decreased genome-wide heterozygosity and increased amount of genome in long ROHs >1Mb, and especially ROHs >2Mb that arose within ∼25 years preceding sampling, the low differentiation cannot be taken as ongoing high gene exchange between Pomerania and Biebrza in the 1990s. Our results imply that, at the time of sampling, Pomerania had been undergoing genomic erosion and its genetic isolation from the remaining meta-population had been increasing due to insufficient immigration. Generally, genetic diversity decline in peripheral populations is related to loss of connectivity with core populations and an increased effect of genetic drift due to population size decrease (Eckert *et al*., 2008). Given the low population size in the 1990s (∼400 reproductively mature individuals), decreased genomic diversity, increased inbreeding and elevated action of genetic drift as shown by relatively low *Ne*, genetic factors, such as deleterious alleles (Kyriazis *et al*., 2021; Gabrielli *et al*., 2026) compromising breeding success and survival, could have contributed to the collapse of the Pomerania population by ∼2022, alongside deteriorating habitat conditions (Tanneberger *et al*., 2008).

We found moderately low genetic diversity in all studied aquatic warbler populations, which matches that of threatened species, consistent with the earlier study (Kubacka *et al*., 2024), and is within the lower values compared to other studied avian taxa (Warren *et al*., 2010; Zhan *et al*., 2013; Huang *et al*., 2013; Li *et al*., 2014, 2022, 2025; Le Duc *et al*., 2015; Corbett-Detig *et al*., 2015; Campana *et al*., 2020; Robinson *et al*., 2021; Dussex *et al*., 2021; Wang *et al*., 2021, 2022; Zou *et al*., 2021; Kyriazis *et al*., 2025a; Chen *et al*., 2025). While genomic heterozygosity per kbp estimates from different studies are not fully comparable due to variation in bioinformatic pipelines and, in some cases, limited sample sizes, they do provide a general insight. Thus, genomic diversity in the aquatic warbler is moderately lowered and might be unmasking its inbreeding load and limiting its evolutionary adaptive potential. It is also falling in time, since Biebrza 2018 showed lower heterozygosity compared to 1997. This could be true for a larger part of the aquatic warbler meta-population. Our results align with the recent study that documented an average 6% loss of genetic variation over the last hundred years across 91 animal species (Leigh *et al*., 2019).

We identified elevated individual genome-wide inbreeding rates and relatedness in Pomerania relative to Biebrza. Sampling in both locations was performed in an area patch of comparable size, and therefore the probability to detect close kin was not dependent on sampling. The Biebrza Valley consists of a large amount of continuous suitable aquatic warbler breeding habitat, while in the end of the 1990s, Pomerania offered approximately 10x less habitat area, scattered between several small patches (see Fig. 1a). Pomerania individuals could have been returning on average more frequently to the same patch and exposed to higher risk of close-kin mating compared to Biebrza individuals, which could have been dispersing more within the valley. As a result, despite low differentiation and high dispersal potential of the aquatic warbler, Pomerania was departing from panmixia and was more prone to inbreeding compared to a core part of the metapopulation.

A study on the common nightjar (*Caprimulgus europaeus*), a migratory and vagile habitat specialist with broad distribution, reports an *F_ROH_* of 0.025 in modern breeding range-margin populations that show weak spatial genetic structure (Day *et al*., 2025). In another highly mobile and long-lived species, the threatened Siberian crane (*Leucogeranus leucogeranus*), *F_ROH_* ranged from 0.044 (historical samples from now nearly extinct West/Central Asian population) to 0.029 (the East Asian core population) (Chen *et al*., 2025). Depletion of local gene pools is particularly pronounced on remote islands (Frankham, 1997; Leigh *et al*., 2019; Gabrielli *et al*., 2026). Strikingly, the median values of *F_ROH_* 0.029-0.053 that we have identified for the aquatic warbler are only slightly above the values found for the Canary population of the Berthelot pipit (*Anthus berthelotii*) with an *F_ROH_* range 0.015-0.039 (Martin *et al*., 2023). The Berthelot pipit is an endemic Macaronesian island species that went through a historical bottleneck during colonisation from mainland Africa ∼2 million years ago. On the other hand, the genomic inbreeding coefficient in aquatic warblers is about an order of magnitude lower than in two endangered island species with a history of a recent drastic bottleneck, the hihi (*Notiomystis cincta*) and the kakapo (*Strigops habroptilus*), for which *F_ROH_* is 0.27-0.29 (Duntsch *et al*., 2023; Tan *et al*., 2026), and 0.15-0.53 (Dussex *et al*., 2021), respectively. In this context, the aquatic warbler presents as a species with clearly elevated, but not extreme genomic inbreeding, compared to other bird taxa.

The increased inbreeding might expose harmful genetic load and increase inbreeding depression risk. We found that the metric of inbreeding depression risk proposed recently by (Kyriazis *et al*., 2025b) – the ratio of *F_ROH_* based on 2- or 1-Mb-long-ROHs to non-ROH heterozygosity – was clearly elevated in Pomerania 1999 relative to Biebrza 1997, which was driven entirely by higher *F_ROH_* in the former. Therefore, aquatic warblers breeding in Pomerania faced a higher risk of expressing unmasked genetic load, i.e. harmful mutations in homozygous state and potentially lower fitness-related traits such as survival and breeding success, but did not show a higher genetic load masked in heterozygous genotypes. Relative to the species analysed by (Kyriazis *et al*., 2025b), the inbreeding depression risk in the aquatic warbler is low. However, as the classification of the risk into high and low is specific to that study, and selection of species could have biased results, comparison of the aquatic warbler inbreeding depression risk should be made with caution.

The pattern of recent *N_e_* shows low effective population size in Pomerania and a much higher Ne in Biebrza. In Pomerania, the most recent *Ne* was ∼100-150 which, in principle, is just above or close to the *Ne* of 50-100 recommended in conservation to avoid short-term negative inbreeding effects and clearly below the 500-1000 threshold to ensure long-term adaptive potential (Franklin, 1980; Frankham *et al*., 2014). Therefore, during the steep decline Pomerania had faced a genetic drift that could have exposed negative effects of inbreeding, and its genetic diversity was being lost too quickly to ensure adaptation to changing environmental conditions. In contrast, in both temporal samples, Biebrza’s *Ne* was more than one magnitude as high as Pomerania’s *Ne*, pointing to a much slower rate of genetic diversity loss in the former. Notably, in Biebrza 2018, the *Ne* estimated with markers present on different chromosomes (indicative of the most recent demographic events) was about 3x as high as the *Ne* quantified using all SNPs (indicative of both older and more recent demographic events). This suggests that Biebrza could have been growing during the study period (compare Fig. 5 in (Santiago *et al*., 2024)) or attracting immigrant birds, which might be an effect of conservation efforts towards improvement of breeding habitat quality across the breeding range that had started in mid-2000s (Tanneberger and Kubacka, 2018). The relative proximity of the Biebrza Valley to other aquatic warbler breeding sites suggests that the Biebrza’s *Ne* estimate could refer to the meta-population formed by breeding sites in eastern Poland, western Belarus, Ukraine, and Lithuania (see Fig. 1a), i.e. nearly the complete extant population of the aquatic warbler in the decades preceding sampling (Flade *et al*., 2018). Overall, *Ne* in Biebrza (or the core meta-population) suggests its resilience to short-term negative inbreeding effects and sufficient long-term adaptive potential, according to the 50/500 and 100/1,000 rules.

We observed systematically lower *Ne* values when estimated with NeEstimator compared to currentNe2. This is consistent with previous simulation findings (Santiago *et al*., 2024) and could be attributable to the downward bias of weak population subdivision and migration on single-population LD estimates in NeEstimator (Ryman *et al*., 2019). Additionally, differences in marker density (20,000 LD-pruned SNPs in NeEstimator versus 1.9 million genome-wide SNPs in CurrentNe2) and residual physical linkage among markers may have contributed to this pattern. Notably, the meta-population *Ne* estimated jointly for Biebrza 1997, and Pomerania 1999 falls intermediate between the estimates obtained for each of these populations separately (Fig. 5a). Because in our analysis CurrentNe2 explicitly accounted for substructuring, this joint estimate (∼555) demonstrates that genetic drift acts more strongly at the meta-population scale than locally within the large Biebrza population and is driven by the small, peripheral Pomerania subpopulation. Finally, our results demonstrate that relying solely on a joint *Ne* estimate following observation of low differentiation (*Fst*= 0.017) can mask the severe demographic contraction and genetic isolation of a peripheral population.

Our study is the first to demonstrate a clear historically recent genetic bottleneck in the aquatic warbler that followed human-caused destruction of European mesotrophic mires. The relatively recent steep decline in *N_e_* in all populations broadly overlaps with the industrial revolution in central Europe and accelerated wetland degradation in the late 19th to 20th centuries, e.g., to enable agricultural use (Joosten and Tanneberger, 2017). This recent genetic bottleneck aligns with the dramatic decline in the aquatic warbler population size since the 1950s, as inferred from ringing recoveries (Briedis and Keišs, 2016). The earlier signal of a past bottleneck in the Pomerania population during the 19th century can be explained by massive decline of wetland ecosystems that started with large drainage projects in confirmed aquatic warbler breeding areas across Germany and Poland in the 17th and 18th centuries (Blackbourn, 2006). Since then, Europe had become one of the major regional drainage hotspots of the world, with more than 50% wetland loss over the last 300 years (Fluet-Chouinard *et al*., 2023). Despite the stepwise drainage, aquatic warblers were still found breeding in many of these wetlands until the late 19th and early 20th century. In the 1960s, the Pomeranian population was still part of a larger meta-population with a greater westward extension and was probably connected to Biebrza and other populations (Glutz von Blotzheim and Bauer, 1991; Helmecke *et al*., 2003). By 2000, the western margin of the aquatic warbler’s breeding range shifted eastwards by nearly 10° from the Netherlands to the Oder (Odra) river (14.35° E), and most breeding sites in central Poland had been abandoned, thus leaving the Pomeranian breeding sites isolated (Flade *et al*., 2018). In contrast, the Biebrza population had not been affected by river regulation and wetland drainage until late 19th century, which lasted until the 1970s (Dyrcz, 2010); this could explain a later genetic bottleneck signal. Because Biebrza forms a meta-population with other breeding sites in Belarus and Ukraine, and – in the past – was likely connected to Russian sites, as far as Western Siberia (Flade *et al*., 2018), the genetic bottleneck in Biebrza must have been inevitably affected by wetland loss (due to peat excavation, drainage and fire) in these locations.

The *Ne*/*Nc* ratio was comparable in both breeding sites and across timepoints, and corresponded to the lower end of values recorded for other studied bird populations (Clarke *et al*., 2024). The singing male censuses available for the aquatic warbler are the best population size estimates available; however, it should be noted that error in population size estimation can distort the *Ne*/*Nc* ratio. The relatively low *Ne*/*Nc* ratio in the aquatic warbler could also stem from the high variance in male reproductive success found in this species (Dyrcz *et al*., 2002; Kubacka *et al*., 2026). Elevated variance in breeding success decreases *Ne* and hence the *Ne*/*Nc* ratio (Waples, 2024). The low *Ne*/*Nc* ratio indicates that a relatively low number of individuals pass genes to next generations, and implies that a high population size is required for the aquatic warbler to ensure long-term adaptive potential, relative to several other bird taxa (Clarke *et al*., 2024).

## Conclusions and conservation implications

We examined genomic erosion in one of the rarest European songbirds, a habitat specialist, which went through a steep recent decline in numbers and contraction of its breeding range due to anthropogenic destruction of fen wetlands, but is still moderately numerous at occupied breeding sites. Our results are relevant to other vagile stenoecious avian taxa.

We show that despite very weak genetic differentiation, geographic isolation of an aquatic warbler range-margin population, Pomerania, had accelerated genetic drift and increased incidence of kin mating. Therefore, loss of genetic diversity and increased inbreeding could have contributed to the near extinction of this population. We thus provide evidence that wetland degradation in recent centuries could have contributed to genomic erosion in the aquatic warbler. Due to drift debt (van Oosterhout *et al*., 2026), it might be putting its populations at risk even today, after habitat degradation had slowed down.

Currently, long-term translocation projects are being carried out to restore the Pomeranian population (Morkvėnas *et al*., 2025). To be successful, these efforts need to be accompanied by extension of local and restoration of stepping-stone breeding habitats, as suggested before in a study on extinction-recolonisation within the aquatic warbler meta-population (Żmihorski *et al*., 2016). Knowledge of past genomic erosion will enable conservationists to predict the impact of genetic diversity loss on population extinction risk in restored populations.

Genetic differentiation from Biebrza based on allele frequency could have lagged behind the genomic erosion identified for Pomerania. Our study illustrates that in a migratory avian species with high capacity for colonising distant breeding sites, delineation of conservation management units needs to be based on genomic condition, and not only on differentiation of allele frequencies. In this and other taxa with very high dispersal potential, gene flow will be better quantified through e.g. kinship analysis (Peery *et al*., 2008; Palsbøll *et al*., 2010).

## ACKNOWLEDGEMENTS

We are grateful to the Biebrza National Park for enabling collection of aquatic warbler samples. The Gugny Field Station of the Białystok University provided workspace and accommodation during fieldwork in 2018. DNA extraction of most samples was carried out at the laboratories of the Senckenberg Natural History Collections in Dresden, with organisational support of Anna Hundsdörfer. The collection of the Biebrza 2018 samples was funded by a grant no. 2016/20/S/NZ8/00434 awarded by the Polish National Science Centre to JK, and the collection of Pomerania 1999 samples was supervised by Dr Bernd Leisler, funded by Max Planck Institute of Animal Behavior and assisted by Grzegorz Kiljan. The infrastructure enabling the curation of the cryocollection at the Museum of Zoology, Senckenberg Natural History Collections Dresden was financed by the „Europäischer Fonds für regionale Entwicklung“ and “Sächsisches Staatsministerium für Wissenschaft und Kunst” (Project „Hochdurchsatztechnik für Umweltschutz-Genetik“, SAB Antragsnr. 100517268). Sequencing was funded by the European Union (EU) under the EU’s Horizon Europe research and innovation programme, co-funded by the Swiss Government and the British Government. Bioinformatic and population genomics analysis was conducted using the high performance computing system at the Interdisciplinary Centre of Mathematical and Computational Modelling, University of Warsaw, Poland. Alina Gerlée prepared the maps with aquatic warbler recent breeding range and historical distribution. The Aquatic Warbler Conservation Team kindly provided data for the former. The Polish Society for Bird Protection (OTOP) contributed to compilation of historical aquatic warbler records. Krystyna Nadachowska-Brzyska provided advice on the bioinformatic and population genomic analysis, and commented on an earlier draft of the manuscript.

## DATA ACCESSIBILITY AND BENEFIT-SHARING

### Data accessibility statement

The raw sequences are archived in the European Nucleotide Archive under the project number PRJEB98878. The bioinformatic pipeline used to process the sequences is available at https://github.com/justyna-kubacka/Acrola_WGS_WPomerania_Biebrza_pipeline.

### Benefit-sharing statement

Not applicable.

## AUTHOR CONTRIBUTIONS

JK designed the study, obtained funding, collected Biebrza 2018 samples, performed labwork with support of MP, supported bioinformatic analysis, led population genomics analysis and wrote the paper. WK led bioinformatic analysis and supported population genomics analysis and method writing. JB collated and interpreted data on historical aquatic warbler records. AD & BG collected samples (Biebrza 1997 and Pomerania 1999, respectively). MP & MW provided long-term DNA storage and resources. All authors edited drafts.

## Notes

https://github.com/justyna-kubacka/Acrola_WGS_WPomerania_Biebrza_pipeline

### Competing Interest Statement

The authors have declared no competing interest.

